# Functional conservation amid diversification of coiled-coil NLR immune receptors across land plants

**DOI:** 10.64898/2026.11.29.769794

**Authors:** Khong-Sam Chia, Kayla Robinson, Tarhan Ibrahim, Himanshu Chhillar, Pingtao Ding, Sophien Kamoun, Tolga O. Bozkurt, Philip Carella

## Abstract

Nucleotide-binding domain and leucine-rich repeat (NLR) proteins are critical intracellular immune receptors in plants. While several members of the coiled-coil (CC) NLR superfamily have prominent roles in flowering plant (angiosperm) immunity, our understanding of their function across the full spectrum of land plant evolution remains limited. Here, we interrogate the functional conservation of CC-NLRs across diverse land plant lineages. We show that amongst the diversification of land plant CC-NLRs, members of the CC_MAEPL_- and CC_RPW8_-NLR clades from non-flowering plants provoke immune-related cell death when expressed in the model angiosperm *Nicotiana benthamiana.* Receptors from non-flowering plants retain key molecular and functional characteristics, requiring conserved motifs within the CC and nucleotide-binding domains to promote receptor localization into punctate foci at cell membranes and cell death, revealing functional compatibility across deep evolutionary divides. Conserved CC_MAEPL_- and CC_RPW8_-NLR activity resulted in severe growth inhibition and hallmarks of cell death in the non-flowering/non-vascular model liverwort *Marchantia polymorpha*. Comparative transcriptomic analyses of CC_RPW8_-NLR activity in both *N. benthamiana* and *M. polymorpha* revealed shared downstream responses, indicative of a common NLR-mediated cell death pathway. Together, these findings suggest that key requirements for CC-NLR function have persisted despite extensive receptor diversification, opening opportunities to transfer immune functions between plant lineages.

## INTRODUCTION

Immune receptors play crucial roles in defense against pathogen invasion across the tree of life. In plants, nucleotide-binding domain and leucine-rich repeat (NLR) proteins are prominent intracellular receptors that detect pathogen virulence signatures (effectors or their activity) and initiate robust defense responses to suppress further infection (Kourelis & van der Hoorn, 2018; Lolle *et al*, 2020). Decades of research have identified >450 functionally characterized NLRs in plants, although these studies focus entirely on the evolutionarily young angiosperm lineage of flowering plants (Kourelis *et al*, 2021). NLRs are present across all major plant lineages, including non-flowering plants that diverged from angiosperms over 500 million years ago (Andolfo *et al*, 2019; Shao *et al*, 2019; Chia *et al*, 2024). However, our current understanding of their functional conservation is limited.

NLRs share a tripartite protein architecture consisting of a variable N-terminal domain involved in immune signalling/execution, a central regulatory NB-ARC (Nucleotide-Binding, Apaf-1, R-proteins, and Ced-4) domain acting as an “on/off” switch, and C-terminal leucine-rich repeats (LRR) that are often involved in pathogen recognition (Sarris *et al*, 2016; Contreras *et al*, 2023). NLR N-terminal domain identity defines each of the three major receptor clades in flowering plants, which includes the four helix-bundle coiled-coil (CC) domain, the Resistance to Powdery Mildew 8 (RPW8) CC domain subtype, and the Toll/interleukin-1 receptor (TIR) domain (Shao *et al*, 2016; Chia & Carella, 2023). In addition, minor clades of atypical NLRs carrying N-terminal α/β hydrolase or protein kinase domains are present in non-vascular/non-flowering bryophytes (Andolfo *et al*, 2019; Shao *et al*, 2019; Chia *et al*, 2024). Although their precise biochemical functions are not yet fully understood, current evidence suggests that these NLR N-termini also provoke immune cell death (Chia *et al*, 2024).

Immune receptors have two fundamental functions: to detect pathogenic/non-self signatures and to mount a subsequent defense response. Singleton NLRs retain both functions, like the ZAR1 CC-NLR that detects the activity of several bacterial pathogen effectors (hopZ1 being its namesake) and directly promotes immune cell death. NLRs can also distribute these two functions across specialized ‘sensor’ and ‘helper’ receptors, which act together to detect effectors and execute immune responses, respectively (Adachi *et al*, 2019b). These relationships can be one-to-one (‘paired’) or can occur across a ‘network’ of one-to-many receptors (Wu *et al*, 2017; Ashikawa *et al*, 2008). Well-established NLR networks in plants include the NRC (NLR-REQUIRED FOR CELL DEATH) and ADR1/NRG1 CC_RPW8_-NLR receptor clades, which typically integrate information from NRC sensors or TIR-NLRs respectively (Wu *et al*, 2017; Jacob *et al*, 2021; Lapin *et al*, 2020).

CC-NLRs are the most widely distributed NLR class in the plant kingdom (Gao *et al*, 2018; Chia *et al*, 2024). Upon activation by pathogens, CC-NLRs assemble into oligomeric ‘resistosome’ complexes that insert into cell membranes and form calcium/ion-permeable pores causing immune-signalling and cell death (Bi *et al*, 2021; Wang *et al*, 2019). Oligomerization and cell death activity are also promoted by ‘autoactivating’ mutations in the conserved NBARC domain (Guo *et al*, 2026; Liu *et al*, 2024). While this model holds true for most singleton/helper CC-NLRs, resistosome dynamics can vary within and between clades. For example, the related ZAR1 and Sr35 CC-NLR receptors form pentameric resistosomes (Bi *et al*, 2021; Förderer *et al*, 2022), NRC2 and NRC6 form hexamers (Toghani *et al*, 2026a; Madhuprakash *et al*, 2024), NRC7 forms undecamers (Toghani *et al*, 2026b), and two CCG10-NLRs (RPS2 and WAI3) form octameric resistosomes (Guo *et al*, 2026). NLR activity is also associated with the formation of punctate foci on cell membranes, where many CC-NLRs target the plasma membrane and CC_RPW8_-NLRs and a truncated CC_G10_-NLR also target organelles (Adachi *et al*, 2019a; Duggan *et al*, 2021; Saile *et al*, 2021; Sunil *et al*, 2024). Irrespective of their localization pattern, the ability of CC-NLRs to target membranes and cause cell death depends on conserved motifs within the primary alpha helix of the CC domain. Angiosperm CC-NLRs typically encode a ‘MADA’ motif comprised of aliphatic amino acids, including key leucine residues essential for cell death (Adachi *et al*, 2019a). Functionally similar motifs have also been identified in the primary alpha helices of CC_RPW8_- and CC_G10_-NLRs (Jacob *et al*, 2021; Guo *et al*, 2026).

Land plants evolved from freshwater algal predecessors over 500 million years ago and have since diverged into the major clades observed today. Our previous work demonstrated that NLR N-terminal domains are functionally conserved across land plants. We discovered that the CC domains of non-flowering plants encode an N-terminal ‘MAEPL’ motif that is functionally equivalent to the MADA motif of angiosperm CC-NLRs (Chia *et al*, 2024). The extent to which full length CC-NLRs are functionally conserved and transferable between diverse plant lineages remains unknown. Previous studies have highlighted the restricted taxonomic functionality (RTF) of NLRs across angiosperms, leaving it an open question as to whether and how non-flowering NLRs can be deployed in flowering plants (Tai *et al*, 1999; Narusaka *et al*, 2013; Zuijdgeest & El Kasmi, 2025).

Here, we investigate CC-NLR functional conservation from bryophytes to angiosperms across the plant kingdom. Using transient agrobacterium-mediated expression assays in the model flowering plant *N. benthamiana,* we show that receptors belonging to the CC_MAEPL_- and CC_RPW8_-NLR clades of non-flowering plants activate immune-related cell death when expressed as autoactivated variants. CC-NLRs from these clades share common biochemical features despite their evolutionary divergence, which included their reliance on key residues in the NBARC and the N-terminal helix of the CC domain, the formation of punctate foci on cell membranes, and activation of downstream transcriptional responses. Importantly, CC-NLRs also provoked immune-related cell death in the model bryophyte *Marchantia polymorpha*, further supporting their functional conservation. Collectively, our data show that CC_MAEPL_-NLR and CC_RPW8_-NLR activity is broadly conserved and transferable across the plant kingdom.

## RESULTS

### CC-NLRs form five clades, two spanning non-flowering lineages

We previously demonstrated that the CC domains of non-flowering plants activate immune cell death when expressed as fusions to eYFP in *N. benthamiana* (Chia *et al*, 2024). In this study, we hypothesized that full-length CC-NLRs are similarly transferable from non-flowering to flowering plants. To investigate this, we first defined evolutionary relationships among diverse CC-NLRs by performing maximum likelihood phylogenetic analysis on the conserved central NB-ARC region of previously annotated CC-type receptors present from algae to angiosperms. We focused on receptors harboring N-terminal domains belonging to an AlphaFold-determined structure cluster (AF-3) of canonical CC-type folds that included keystone angiosperm receptors like ZAR1, MLA10, RPS2, and ADR1 (Chia *et al*, 2024). Maximum likelihood phylogenetic analysis revealed that AF-3 cluster CC-NLRs are subdivided into five distinct clades (Fig. 1A). Three clades contained NLRs exclusive to angiosperms, while the remaining two clades included NLRs from various land plant lineages (Fig. 1B). We defined each clade by representative CC-NLRs, which identified the angiosperm-specific clades as harboring MLA10 (I), ZAR1 (II), and RPS2 (III: CC_G10_-NLRs). In contrast, clades IV and V contained NLRs from a wider range of plant lineages. Clade IV consisted of CC_MAEPL_-NLRs from non-flowering plants (bryophytes, lycophytes, monilophytes, gymnosperms), whereas clade V CC_RPW8_-NLRs were present amongst all tested lineages (Fig. 1B). Collectively, these results define key evolutionary relationships amongst the broadly distributed CC-NLR superfamily, identifying CC_MAEPL_- and CC_RPW8_-NLRs as the prominent subclades encoded in non-flowering plants.

**Figure 1.**
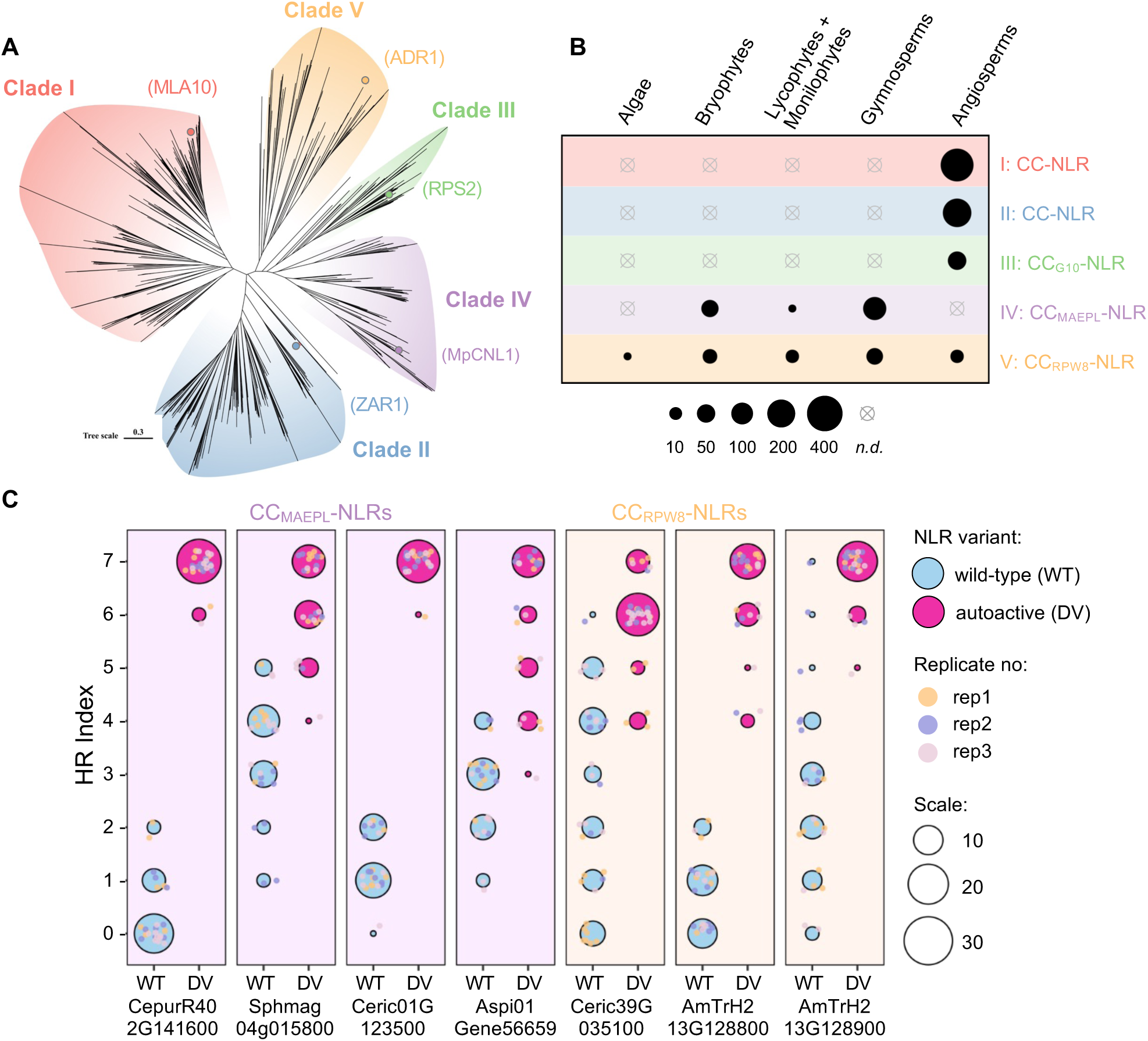
CC_MAEPL_- and CC_RPW8_-NLRs from non-flowering plants retain immune activity in the flowering plant *Nicotiana benthamiana*. **A.** Maximum likelihood phylogeny of diverse plant CC-NLRs based on the conserved NB-ARC regulatory domain, illustrating five distinct clades. Representative examples for each clade are highlighted, including MLA10, ZAR1, MpCNL1, ADR1, and RPS2. Tree scale indicates substitutions per site. **B.** Heatmap summarizing the distribution of NLRs from each clade across various plant lineages, with dots size indicating the respective abundance within each lineage. **C.** Quantification of immune (HR, hypersensitive response) cell death caused by the transient expression of CC-NLRs in *N. benthamiana* leaves. Scoring (HR index) was performed 7 d post agroinfiltration and is represented as dot plots. Dot size reflects the number of samples with a given score, while different colors indicate individual experimental replicates. Each replicate includes at least six infiltration sites per experimental replicate.

### CC_MAEPL_- and CC_RPW8_-NLRs from non-flowering plants and a basal angiosperm provoke cell death in the angiosperm *Nicotiana benthamiana*

To determine whether the CC-NLRs of diverse plants are functionally conserved, we screened CC_MAEPL_ (n=14, non-flowering plants) and CC_RPW8_ (n=13, non-flowering plants and the basal angiosperm *Amborella trichopoda*) NLRs for their ability to activate cell death when transiently expressed in *N. benthamiana*. Wild-type (WT) receptors were compared against auto-activated variants carrying a D-to-V mutation (DV) in the conserved ‘MHD’ motif that typically promotes NLR activity in angiosperms (Gabriëls *et al*, 2007; Tameling *et al*, 2006). CC-NLRs were C-terminally tagged with 6xHA and macroscopic cell death phenotypes were quantified 7 days post agroinfiltration in *N. benthamiana* leaves using a ‘hypersensitive response’ HR index (Fig. 1C, Fig. S1A). Amongst all NLRs tested, we identified four CC_MAEPL_ and three CC_RPW8_ NLRs that produced strong immune cell death phenotypes for DV variants compared to inactive (or less active) WT controls (Fig. 1C). CC_MAEPL_-NLRs included *CepurR40.2G141600* and *Sphmag.04g015800* from the mosses *Ceratodon purpureus* and *Sphagnum magellanicum*, *Ceric.01G123500* and *Aspi01Gene56659* from the ferns *Ceratopteris richardii* and *Alsophila spinulosa*. Additionally, *AmTrH2.13G128800* and *AmTrH2.13G128900* from the basal angiosperm *Amborella trichopoda* and *Ceric.39G035100* from the fern *C. richardii* are CC_RPW8_-NLRs that showed a stronger cell death phenotype in the DV variant background relative to WT. Of the remaining CC-NLRs tested, eleven showed little to no activity (seven CC_MAEPL_, four CC_RPW8_) or were strongly autoactive (three CC_MAEPL_, six CC_RPW8_) for both WT and DV variants (Fig. S1A). Importantly, immunoblots confirmed stable expression of CC-NLR proteins, except for a minority of NLRs inducing strong cell death phenotypes (Fig. S2). Together, these data demonstrate that divergent CC-NLRs from non-flowering plants are functionally conserved and broadly transferable to a eudicot angiosperm system.

In angiosperms, some NLRs function through helper networks to induce cell death and immunity (Contreras *et al*, 2023a). To rule out the possibility that non-flowering CC-NLRs inadvertently function through helper NLRs in *N. benthamiana,* we tested the autoactive DV variants of all seven functionally transferable CC-NLRs in the helperless *nrc2/3/4* (lacking the NRC pathway) and *adr1/nrg1* mutant (lacking helper CC_RPW8-_NLRs) backgrounds and examined cell death phenotypes relative to wildtype controls. In all mutant backgrounds, we observed strong cell death phenotypes similar to wild-type plants (Fig. S3A). We also tested constitutively active non-flowering CC-NLRs and these were also active in helperless *nrc2/3/4* and *adr1/nrg1* mutants (Fig. S3B). Collectively, these data suggest that CC_MAEPL_- and CC_RPW8_-NLRs function autonomously to promote cell death when expressed in *Nicotiana*.

### Conserved receptor motifs underpin CC_MAEPL_ and CC_RPW8_ activity

Several conserved amino acid sequence motifs underpin NLR activity in flowering plants. These include critical hydrophobic leucine residues within the primary alpha helices of diverse coiled-coil domains (Adachi *et al*, 2019a; Chia *et al*, 2024; Jacob *et al*, 2021; Ibrahim *et al*, 2026) alongside key functional motifs within the NB-ARC like the Walker A motif (or ‘P-loop’) that regulates ATP binding and the ‘MHD’ motif that mimics activation when altered (Bendahmane *et al*, 2002; Tameling *et al*, 2006) (Fig. 2A). CC-NLR activity is generally impaired by mutations in the P-loop region of the NB-ARC (KR: K-to-R, or GK-to-AA) or in the primary alpha helices of CC domains (LE: L-to-E), whereas DV mutations lead to autoactivation. First, we performed multiple sequence alignments of the NB-ARC and CC domains of diverse CC_MAEPL_- and CC_RPW8_-NLRs to confirm the conservation of these motifs in non-flowering plants (Fig. S4). Next, we examined their functional relevance by introducing corresponding mutations into autoactive receptors (DV) and comparing their activity against WT and DV controls in *N. benthamiana* leaves. As anticipated, autoactive DV variants again triggered strong cell death phenotypes relative to WT receptors (Fig. 2B). Mutations in conserved leucine residues of CC_RPW8_ and CC_MAEPL_ primary helices completely abolished the cell death phenotypes of autoactivated CC-NLRs (DV-LE double mutants), consistent with previous work in CC_RPW8_-NLRs in angiosperms (Jacob *et al*, 2021) and CC_MAEPL_-eYFP studies in angiosperms and bryophytes (Chia *et al*, 2024). By comparison, P-loop mutations largely reduced the autoactive phenotypes (DV-KR or DV-GKAA) of nearly all receptors, apart from Aspi01Gene56659 (CC_MAEPL_-NLR) and AmTrH2.13G128900 (CC_RPW8_-NLR). This is not entirely surprising, as previous studies have shown that P-loop mutations do not always fully suppress CC-NLR activity, especially in CC_RPW8_-type helper NLRs (Bonardi *et al*, 2011; Jacob *et al*, 2021). Importantly, immunoblotting confirmed that the reduction in cell death was not due to lack of protein expression (Fig. S5). These results demonstrate that non-flowering CC-NLRs rely on conserved sequence motifs for their immune-related functions *in planta*.

**Figure 2.**
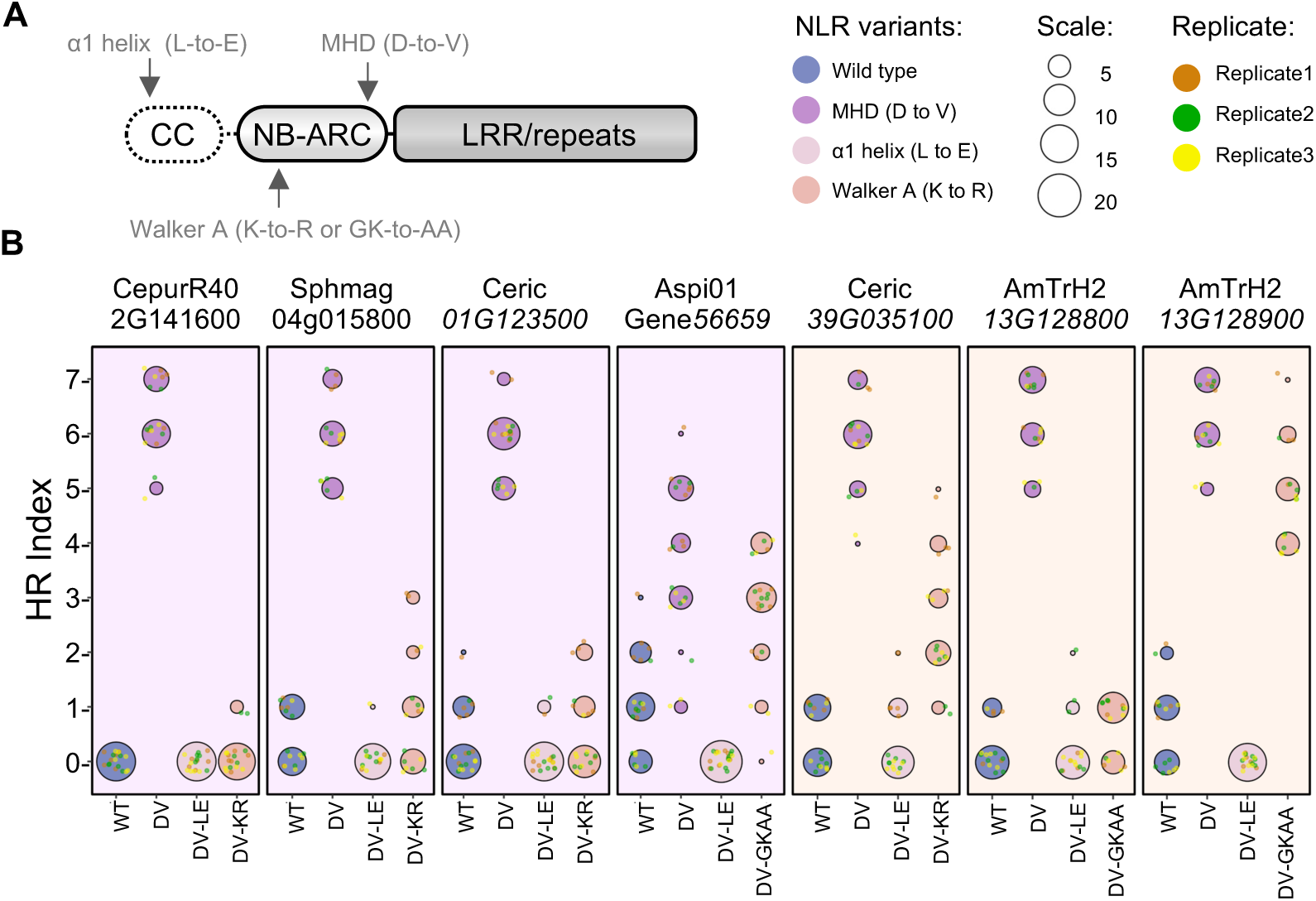
Conserved motifs in the CC and NB-ARC domains underpin CC_MAEPL_- and CC_RPW8_-NLR activity. **A.** Schematic illustrating the approximate location of conserved sequence motifs in CC-NLRs. The three conserved motifs tested include conserved leucine residues in the CC domain α1 helix, the Walker A (P-loop) motif, and the MHD motif. Constructs were mutated at specific amino acids: for the a1 helix isoleucine (I) or Leucine (L) residues were substituted to glutamates (E); conserved lysines (K) were replaced with arginines (R) in P-loop motifs; and conserved aspartic acid (D) residues were substituted with valine (V) in MHD motifs. **B.** Quantification of immune-related cell death (HR; hypersensitive response) phenotypes caused by the transient expression of CC-NLRs (eYFP tagged at C-terminus) harbouring different mutations on conserved motifs. Scoring (HR index) was performed 7 d post agroinfiltration of indicated constructs and each score is represented within dot plots. Dot size reflects the number of replicates at that score for the indicated treatment. Different colors indicate individual experimental replicates (minimum three independent replicates). Each independent replicate includes at least six infiltration sites.

### CC_MAEPL_-NLRs localize to punctate foci at endomembrane compartments

Several canonical CC-NLRs form puncta at the plasma membrane upon activation (Adachi et al., 2019a; Duggan et al., 2021). NRG1-like CC_RPW8_-NLRs from several plant species form puncta at the chloroplast envelope, and activated NbNRG1 also localises to other organellar membranes (Ibrahim et al., 2026). To determine the localization profile of non-flowering plant CC-NLRs, we C-terminally tagged DV-LE receptors (autoactivation, no cell death) with eYFP and performed confocal microscopy alongside plasma membrane and various organelle membranes using transient agrobacterium-mediated expression in *N. benthamiana.* CC_MAEPL_-NLRs localized to punctate foci associated with endomembrane compartments, most notably the endoplasmic reticulum (ER), as indicated by co-expression of an ER-retained SP-RFP-HDEL marker (Fig. 3) compared to other membrane markers (Fig. S6). In contrast, DV-LE variants of the CC_RPW8_-NLRs from *Ceratopteris richardii* and *Amborella trichopoda* formed puncta at the chloroplast envelope when expressed in *N. benthamiana* (Ibrahim et al., 2026).

**Figure 3.**
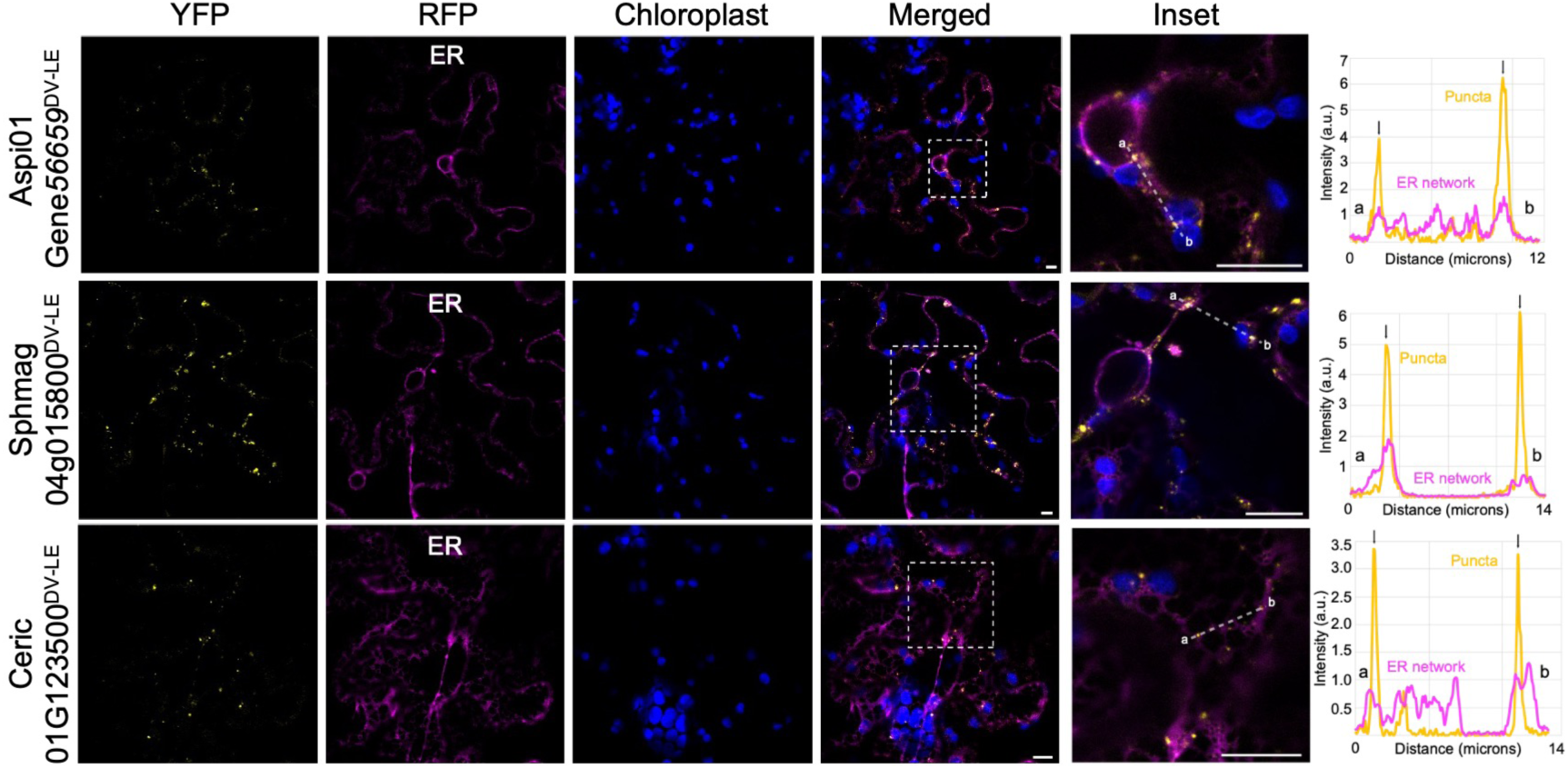
Autoactivated CC_MAEPL_-NLRs form punctate foci at the endoplasmic reticulum. Confocal fluorescence microscopy shows the localization of autoactivated CC_MAEPL_-NLRs (C-terminal eYFP) carrying α1 helix mutations to suppress cell death (DV-LE) alongside an endoplasmic reticulum (ER) marker (SP:RFP:HDEL) through transient assays in *N. benthamiana* leaves. Images were acquired 24 h post agroinfiltrations. Chloroplasts are visualized using auto-fluorescence at 648-709 nm. Plastid autofluorescence is false-colored in blue. Scale bars = 10 μm. Images are representative of two experimental replicates. Dashed lines in the inset panel correspond to the line intensity plot indicating the relative fluorescence across the marked area. The lines in the intensity plot are colored according to the fluorescent tags used. a.u., arbitrary units.

### Autoactivated CC_MAEPL_- and CC_RPW8_-NLRs provoke immune-related cell death and signalling in the liverwort *Marchantia polymorpha*

The functional conservation of CC_MAEPL_- and CC_RPW8_-NLR activity in *N. benthamiana* led us to investigate whether these receptors trigger immune-related responses in non-flowering plants. To explore this, we utilized *Marchantia polymorpha*, a model liverwort (bryophyte) that diverged from *N. benthamiana* over 450 million years ago (Bowman *et al*, 2022). Leveraging an estradiol-based (XVE) conditional expression system (Furuya *et al*, 2022), we interrogated the function of a CC_RPW8_-NLR (Ceric.39G035100) and CC_MAEPL_-NLR (Ceric.01G123500) each from the fern *C. richardii* alongside a native *M. polymorpha* CC_MAEPL_-NLR (Mp3g09220). We focused on four key receptor variants; the wildtype version of each receptor (WT), an autoactive variant (DV), an autoactive variant with mutated N-terminal leucine residues (DV-LE), and an autoactive variant carrying a P-loop mutation (DV-KR). The impact of each receptor variant was assessed by placing *M. polymorpha* gemmae (asexual propagules) directly onto solid media supplemented with estradiol or a DMSO buffer control and assessing growth phenotypes over a 14-day period. The wildtype (‘inactive’) versions of Ceric.39G035100 (CC_RPW8_-NLR) and Mp3g09220 (CC_MAEPL_-NLR) showed little impact on *M. polymorpha* growth over 14 days on estradiol, similar to all DMSO controls (Fig. 4A). By contrast, Ceric.01G123500 (CC_MAEPL_-NLR) showed greater autoactivity, with plants grown on estradiol smaller and misshaped compared to DMSO controls (Fig. S7A). The autoactive DV variants of all three receptors showed clear signs of growth inhibition consistent with immune activation. Mutating conserved leucine residues in the N-terminal alpha helices suppressed growth inhibition for both CC_RPW8_- and CC_MAEPL_-NLRs, whereas the P-loop mutation suppressed growth inhibition only for CC_MAEPL_-NLRs (Fig. 4A). This is consistent with observations in *N. benthamiana* (Fig. 2), where the P-loop mutation did not fully suppress cell death triggered by the CC_RPW8_-NLR Ceric.39G035100. Similar results were obtained in two independent transgenic lines for each construct, with immunoblot analyses confirming detectable protein expression for all NLR variants (Fig. S7B).

**Figure 4.**
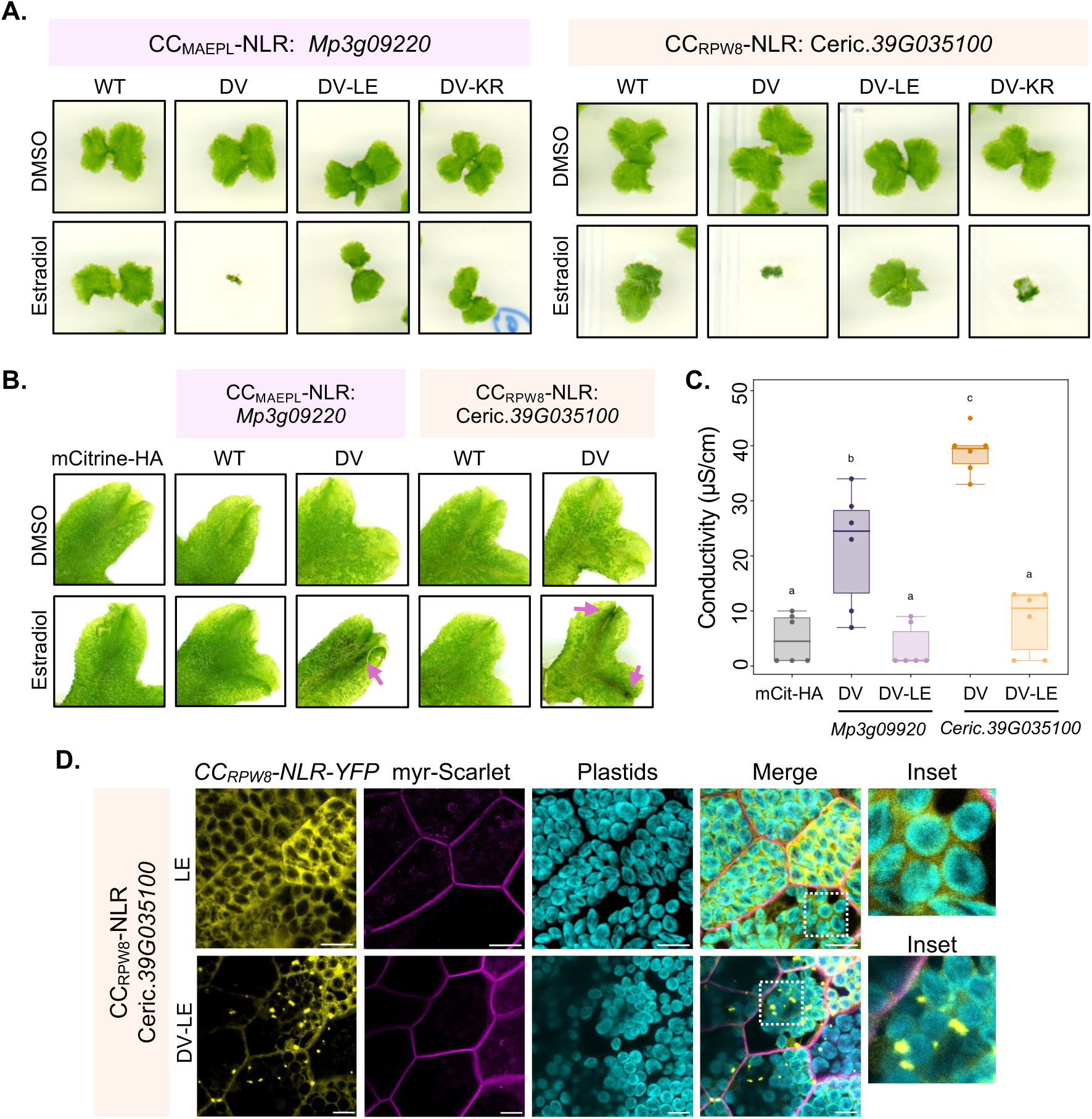
CC_MAEPL_- and CC_RPW8_-NLRs trigger immune-related cell death in the liverwort *Marchantia polymorpha*. **A.** Macroscopic phenotypes of Marchantia transgenic lines expressing different CC-NLR variants. Wildtype (WT), autoactive (DV variant), and inactivated P-loop (DV-KR) and CC a1 helix (DV-LE) receptors from the CC_MAEPL_ (*Mp3g09220*) and CC_RPW8_ clades (*Ceric.39G035100*) were assessed. Phenotypes documented 14 days after plating gemmae on either DMSO plate or 10 uM Estradiol plates are shown (n = 5 plants per treatment per experiment). This experiment was performed 3 times with similar results. **B.** Macroscopic phenotypes of three-week-old Marchantia transgenic lines expressing different CC-NLR variants 3 days post treatment with estradiol (50 μM) or DMSO (0.25%). **C.** Conductivity (μS/cm) of *Marchantia* thalli treated with estradiol (50 μM) at 3 days post harvest. Boxes show the median and interquartile range, whiskers extend to 1.5× the interquartile range, and individual measurements are overlaid. Each measurement represents one biological replicate of five pooled leaf discs (4 mm diameter); *n* = 3 biological replicates per genotype per experiment, from 2 independent experiments. Groups sharing a letter are not significantly different (one-way ANOVA followed by Tukey’s HSD, α = 0.05). **D.** Confocal fluorescence microscopy shows the localization of CC_RPW8_-NLR (*Ceric.39G035100),* either non-active (LE) or auto-active (DV-LE) alongside an myr-mScarlet membrane marker in *M. polymorpha*. Images were acquired 24 h post estradiol treatment (20 *µ*M) in Ceric.39G035100-LE-eYFP/myr-mScarlet (XVE:Ceric.39G035100-LE-eYFP/MpEF1a:myr-mScarlet) and Ceric.39G035100-DV-LE-eYFP/myr-mScarlet (XVE: Ceric.39G035100-DV-LE-eYFP/MpEF1a:myr-mScarlet) transgenic lines. Plastid autofluorescence is false-colored in cyan. Scale bars = 10 *µ*m.

We next examined CC-NLR activity in mature *M. polymorpha* thalli in XVE:CC-NLR expression lines by pressure infiltrating estradiol vs DMSO buffer. Here, we focused on comparisons between Ceric.39G035100 (CC_RPW8_-NLR) and Mp3g09220 (CC_MAEPL_-NLR) lines exhibiting clear phenotypes in gemma-based plate assays. Estradiol treatment led to phenolic accumulation at the apical notches of both DV variants but not WT receptors or an mCitrine-HA control lines which remained healthy and green similar to all DMSO controls (Fig. 4B). This is consistent with established CC-mediated cell death phenotypes seen for eYFP-tagged CC_MAEPL_ and the angiosperm MLA10 CC domain expressed in *Marchantia* (Chia *et al*, 2024). Importantly, both the N-terminal LE mutations and NB-ARC KR mutations suppressed this phenotype (Fig. S7C).

To further investigate CC-NLR-mediated responses in Marchantia, we performed ion leakage assays, which function as a proxy for immune-related cell death. Sample conductivity was highest in estradiol-treated DV variant samples 3 days post-harvest (dph), while the control XVE::mCitrine-HA and XVE::CC-NLR^DV-LE^ lines showed minimal conductivity (Fig. 4C), suggesting that autoactive CC-NLRs promote immune-related cell death in *Marchantia.* Next, we examined whether puncta formation is a shared feature of CC activity in *Marchantia*. Since we previously localized the MAEPL-type MpCNL1^CC^ domain to punctate structures in *Marchantia* (Chia *et al*, 2024), we focused on CC_RPW8_-NLR localization. To this end, we generated transgenic *Marchantia* carrying estradiol-inducible XVE:Ceric.39G035100^DV-LE^-eYFP (autoactivated, no cell death) or an XVE:Ceric.39G035100^LE^-eYFP control alongside a constitutively expressed plasma membrane–localized myristoylated-mScarlet (myr-mScarlet). We observed discrete puncta formation in XVE:Ceric.39G035100^DV-LE^-eYFP, which occurred at the cell periphery as well as chloroplasts (Fig. 4D). This is consistent with Ceric.39G035100 localization patterns observed in *N. benthamiana* (Ibrahim *et al*, 2026). Taken together, our data demonstrate that CC-NLRs similarly trigger immune-like responses in *M. polymorpha,* suggesting broad functional conservation of receptor activity across plants.

### A functionally conserved fern CC_RPW8_-NLR promotes a common cell death response in divergent plants

The CC_RPW8_-NLR clade spans the broadest evolutionary range within the plant kingdom. For this reason, we explored the extent to which a CC_RPW8_-NLR would provoke similar downstream signalling in non-flowering and flowering plants. To accomplish this, we chose the Ceric.39G035100 CC_RPW8_-NLR that promotes strong immune-related cell death phenotypes in both *Marchantia* and *Nicotiana* (Fig. 1 and 4). Differential gene expression analysis (log2 fold change of |LFC| ≥ 1 and adjusted p value of ≤ 10⁻³) identified 565 upregulated and 584 downregulated genes at 24 hours post estradiol treatment in the *Marchantia* XVE:CC_RPW8_-NLR^DV^ line relative to mCitrine-HA controls (Fig. 5A; Data S1). This showed an >88% overlap when compared against an existing RNAseq dataset of CC_MAEPL_-eYFP expressing *Marchantia* (Chia *et al*, 2024), with 1018/1149 CC_RPW8_-NLR responsive genes represented within the XVE:CC_MAEPL_-eYFP dataset (Fig. 5B). Next, we performed RNAseq in *N. benthamiana* plants agroinfiltrated with autoactivated Ceric.39G035100 CC_RPW8_-NLR^DV^ and a GUS-eYFP control. Leaves harvested 5 hours post estradiol treatment showed 3853 upregulated and 2117 downregulated genes upon CC_RPW8_-NLR^DV^ expression relative to controls (Fig. 5C; Data S1). Comparisons against existing RNAseq performed using CC_MAEPL_-eYFP and the angiosperm MLA10 CC-eYFP in *N. benthamiana* exhibited 58% overlap in expression profiles, with a total of 3468 genes being similarly impacted by all three constructs (Fig. 5D).

**Figure 5.**
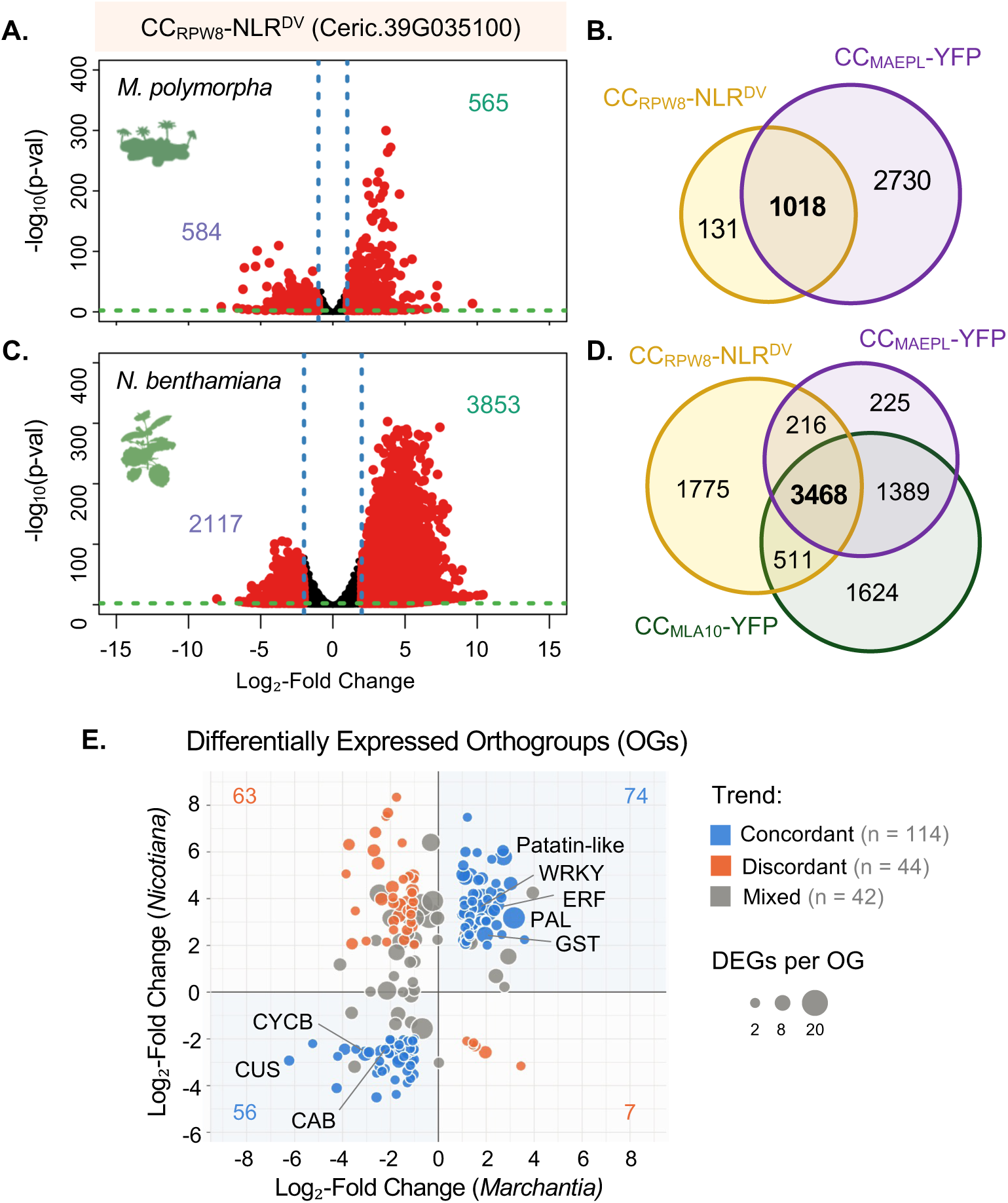
A CC_RPW8_-NLR activates common transcriptional responses in flowering and non-flowering plants. **A.** Volcano plot showing differential expression analysis of transgenic *Marchantia polymorpha* lines conditionally expressing (24 hours post estradiol induction) an autoactivated CC_RPW8_-NLR^DV^ (Ceric.39G035100) relative to an mCitrine-HA control. Differentially expressed genes (DEGs) with a log2Fold-change |LFC| ≥ 1 and adjusted p value ≤ 10⁻³ are highlighted in red as up- or down-regulated. **B.** Venn diagram showing overlapping DEGs shared between CC_RPW8_-NLR^DV^ (Ceric.39G035100, this study) and a previously published dataset generated under comparable conditions using CC_MAEPL_-eYFP in *M. polymorpha* (Chia et al, 2024). **C.** Volcano plot showing differentially expressed genes in *N. benthamiana* leaves transiently expressing (5 hours post estradiol induction) autoactivated CC_RPW8_-NLR^DV^ (Ceric.39G035100) relative to a GUS-eYFP control. DEGs with |LFC| ≥ 2 and adjusted p value ≤ 10⁻³ are highlighted in red as up- or down-regulated. **D.** Venn diagram showing overlapping DEGs shared between CC_RPW8_-NLR^DV^ (Ceric.39G035100, this study) and previously published datasets generated under comparable conditions using CC_MAEPL_-eYFP and CC_MLA10_-eYFP in *N. benthamiana* (Chia et al, 2024). **E.** Orthology analysis of Marchantia and Nicotiana genes differentially expressed upon CC_RPW8_-NLR^DV^ (Ceric.39G035100) induction. Differentially expressed orthogroups (OGs) are displayed as the mean LFC value of all genes within an OG per species. The number of OGs included in the analysis are indicated and OGs of functionally relevant genes are highlighted.

Next, we compared expression profiles of CC_RPW8_-NLR activity in *Marchantia* and *Nicotiana* through orthology analysis of differentially expressed genes. This was achieved using previously assigned orthogroups spanning 8 species (Chia *et al*, 2024), which identified 200 distinct orthogroups showing differential expression in both *Marchantia* (313 genes) and *Nicotiana* (555 genes) (Data S1). Overall, we observed a common trend of regulation for many orthologous differentially expressed genes, where 114 orthogroups were concordant (same direction of regulation in both species), 44 were discordant (consistent opposite direction of regulation in one species relative the other), and 42 were mixed (inconsistent direction of regulation within one or both species) (Fig. 5E; Fig. S8). Commonly upregulated orthogroups included WRKY (OG0000902) and ERF (OG0000269) transcription factors associated with immunity, phenylalanine ammonia lyase (PAL) enzymes involved in phenylpropanoid biochemistry (OG0000193), and glutathione-S-transferases (GST; OG0000209) and patatin-like phospholipases (OG0000237) associated with cell death. Commonly downregulated orthogroups included genes associated with growth and development such as cyclin-B (CYCB; OG0000301), cutin synthase (CUS; OG0002210), and chlorophyll-A/B-binding proteins (CAB; OG0000108). These trends are consistent with responses elicited by CC_MAEPL_-mediated cell death in *Marchantia* and *Nicotiana* (Chia *et al*, 2024), supporting the idea of an ancestral molecular response to CC-NLR activity that is shared across land plants.

## DISCUSSION

In this study, we demonstrated the functional conservation of CC-NLR activity across 500 million years of plant evolution. Heterologous expression of non-flowering CC-NLRs from the CC_MAEPL_ and CC_RPW8_ lineages in the angiosperm model *N. benthamiana* showed cross-lineage activation of immune responses. Phylogenetic analyses show that CC-NLRs arose early during the evolution of land plants (Andolfo *et al*, 2019; Chia *et al*, 2024; Gao *et al*, 2018) and our data demonstrate that immune receptors from two widespread clades have retained their biochemical functions.

We previously showed that the CC domains of land plants are sequence-diverse, however their predicted structure and cell death-promoting function (as fusions to eYFP) are similar across diverse plants (Chia *et al*, 2024). Here, we investigated the functional conservation of full-length CC-NLR immune receptors present within non-flowering plants. Using phylogenetic analysis of the conserved NB-ARC domain, we found that angiosperm CC-NLRs largely group together. One major exception is the CC_G10_-NLRs, which form a monophyletic group that clusters distinctly from other CC-NLRs (Seo *et al*, 2016). The CC_G10_ clade has also been referred to as ancient and autonomous NLRs (ANLs) and include singleton-type receptors such as Pvr4, Tsw, RPS2 and WAI3 (Lee *et al*, 2021; Guo *et al*, 2026). In our analyses, CC_G10_, CC_RPW8_, and CC_MAEPL_ formed a monophyletic branch, suggesting they may have evolved from a common ancestor. CC_MAEPL_ and CC_G10_ diverged into clades containing only non-flowering and flowering NLRs, respectively, whereas CC_RPW8_ contains NLRs from all plant lineages.

The CC_MAEPL_-NLRs of non-flowering plants act autonomously when expressed in *Nicotiana*. This supports the idea that CC_MAEPL_ clade receptors are executors of immunity (helpers and/or singletons) rather than sensors, which is further supported by their close evolutionary relationship to the helper CC_RPW8_ and singleton CC_G10_ NLR clades (Castel *et al*, 2019; Lee *et al*, 2021). Whether resistosome formation and subcellular localization dynamics are shared amongst all three of these clades remains to be explored. CC_MAEPL_-NLRs predominantly targeted the ER in *Nicotiana*, whereas non-flowering CC_RPW8_-NLRs notably target chloroplasts in *Nicotiana* (Ibrahim *et al*, 2026) and *Marchantia* (this study). Whether CC_G10_-NLRs also preferentially target organelles remains to be tested at scale, though it is conceivable given the tonoplast localization of truncated CC_G10_ in *Arabidopsis* (Sunil *et al*, 2024). Whether these ancestral clades emerged from a single organelle targeting immune receptor and subsequently diversified to attack different subcellular compartments remains an intriguing hypothesis to explore. In addition, how the size and structural dynamics of activated resistosomes contribute to these dynamics is also an outstanding question. Activated CC_G10_-NLRs form octameric resistosomes in cryo-EM experiments whereas CC_RPW8_-NLRs and CC_MAEPL_-NLRs remain unresolved. Future experiments focusing on a comparative biochemical analysis of all three clades will provide an extensive breadth of comparison to resolve a deeply rooted and broadly distributed receptor class. Further comparisons against angiosperm-specific CC-NLR clades such as NRCs or singletons like ZAR1 will likely reveal how these dynamics diversified over time.

Our results challenge the perceived notion of NLR immune receptor restricted taxonomic functionality (RTF), as previous studies demonstrate that the NLRs of angiosperms, separated by tens of millions of years of evolution, are not easily transferred (Tai *et al*, 1999; Hatta *et al*, 2021; Witek *et al*, 2016). However, the principle of functional conservation and free transfer of non-flowering plant receptors is limited only to the execution phase of CC-NLR activity rather than the general perception/activation functions of immune receptors. Indeed, the CC domains of diverse angiosperm NLRs, as well as helper NLRs like NRCs and ADR1/NRG1, are more widely transferable across angiosperms owing to their autonomy in promoting cell death (Wróblewski *et al*, 2018; Adachi *et al*, 2019a; Chia *et al*, 2024; Jacob *et al*, 2021; Du *et al*, 2025). RTF is likely to be a property of missing recognition functions that co-evolved specifically within a given species (e.g. lack of guardees, incompatible helpers, absent signalling pathways), rather than a general inability of a receptor to function across diverse taxa. In support of this idea, recent interfamily transfer of the pepper Bs2 and *Nicotiana* NbNRC2 sensor and helper pair led to successful resistance to *Xanthomonas* species carrying the AvrBs2 effector in the monocot *Oryza sativa* (Du *et al*, 2025). The functional transfer of the singleton ZAR1 CC-NLR was similarly achieved by co-transfer alongside corresponding RLCK partners (Adachi *et al*, 2023). Whether it is possible to transfer both the perception and activation functions of non-flowering plant CC-NLRs remains to be discovered, however a full understanding of the proteins involved in effector detection and receptor activation are likely critical for engineering resistance across plant lineages.

Beyond receptor activity itself, our data indicate that the downstream consequences of CC-NLR function are shared across land plants. In *M. polymorpha*, overexpression of autoactivated CC_RPW8_-NLR^DV^ from the fern *C. richardii* elicited key hallmarks of immune activation that included electrolyte leakage and macroscopic cell death symptoms mirroring phenotypes provoked by this receptor family in angiosperms (Jacob *et al*, 2021; Lapin *et al*, 2019; Collier *et al*, 2011). Comparative transcriptomics of the same receptor across distantly related hosts indicates that this phenotypic similarity extends to the underlying transcriptional programme. We recovered a consistent core of concordantly regulated gene families in *Marchantia* and *Nicotiana* despite over 450 million years of evolutionary diversity separating these lineages. Orthogroups upregulated in both species included canonical defense and stress-related gene families like phenylalanine ammonia lyase and chalcone/stilbene synthases of the phenylpropanoid pathway, cytochrome P450s, glutathione S-transferases, and transcription factors (WRKY and ERF), whereas concordant downregulated genes were associated with growth and photosynthesis as expected for an activated immune receptor (Hu *et al*, 2026; Saile *et al*, 2020). Notably, similar functional categories are induced in *M. polymorpha* upon CC_MAEPL_-eYFP domain expression (Chia *et al*, 2024) and are commonly activated during infection by diverse pathogens (Carella *et al*, 2019; Grenz *et al*, 2024; Redkar *et al*, 2022; El Mahboubi *et al*, 2026). This suggests that autoactivated CC-NLRs engage a transcriptional programme that *Marchantia* also deploys against genuine microbial threats. Differences between CC-NLR-regulated orthogroups were also observed in both directions, indicating that an ancestral transcriptional response is overlaid by lineage-specific elaborations that evolved as these lineages diverged from one another. Collectively, our findings support the idea that CC-NLRs and the cell death programme they activate were established early in land plant evolution and have since been maintained across diverse plant lineages.

## METHODS

### Plant growth details

*M. polymorpha* (TAK1) plants were cultivated axenically from gemmae and grown under long-day conditions (16 h light, ∼80 μE, using NET-55-01-11 LED or Sylvania F36W865 fluorescent lighting) on half-strength MS medium (pH 6.7) supplemented with B5 vitamins at 20–22°C. *N. benthamiana* plants were grown in soil under controlled conditions, with a long-day photoperiod (16 h light; 160–200 μE, using Sylvania F58W/GRO fluorescent lighting) at 22°C.

### Transient Agrobacterium-mediated expression and cell death assays

Transient expression of all constructs in *N. benthamiana* was conducted via agroinfiltration, following established protocols (Adachi *et al*, 2019a). In brief, fully expanded leaves of 4-week-old *N. benthamiana* plants were infiltrated with *Agrobacterium tumefaciens* strain GV3101 containing the binary expression plasmids mixed at a 1:1 ratio with a suspension of *A. tumefaciens* containing the p19 silencing suppressor. Bacterial cells were resuspended in a fresh infiltration buffer (10 mM MES-KOH, 10 mM MgCl₂, and 150 µM acetosyringone, pH 5.6) and adjusted to an OD600 of 0.3. Hypersensitive response (HR) cell death phenotypes were assessed using an HR index ranging from 0 (no visible symptoms) to 7 (fully confluent cell death).

### Phylogenetic analysis of non-flowering NLRs

For phylogenetic analysis, we first generated amino acid sequence alignments using only the NB-ARC domains of predicted NLRs using MAFFT. After trimming the alignment with trimAl, we used IQ-TREE (v2.2.2.6) to perform maximum likelihood phylogenetic analysis with bootstrapping (iqtree2 -s AF3_phyTRIM -m TEST -alrt 1000 -bb 1000). The ModelFinder option identified ‘JTT+F+G4’ as the optimal substitution model for our dataset.

### Cloning

For all non-flowering NLRs, codon-optimized versions of both WT and DV variants were synthesized with flanking BsaI restriction sites (Azenta). Final constructs for HR cell death assays were assembled using the Modular Cloning (MoClo) system with the following components: pICH85281 (mannopine synthase promoter + W [MasWpro], Addgene #50272), pICSL50009 (6xHA, TSL SynBio) or pICSL50005 (eYFP, TSL SynBio), pICSL60008 (Arabidopsis heat shock protein terminator [HSPter], TSL SynBio), and the binary vector pICH47742 (Addgene #48001). MADA/MAEPL and P-loop mutants were generated via site-directed mutagenesis by introducing point mutations into the corresponding nucleotides using primers listed in Data S2. Estradiol-inducible constructs were generated using the Modular Cloning (MoClo) system in a two-step process. In the first step, BsaI-mediated MoClo assembly was performed using the following components: pICSL12005 (LexA promoter), the target gene fragment (synthesized or amplified by PCR), pICSL50007 (3xFLAG, Addgene #50308), pICSL60008 (Arabidopsis heat shock protein terminator [HSPter], TSL SynBio), and the binary vector pICH47742 (Addgene #48001). In the second step, BpiI-mediated assembly was used to combine the previously generated constructs with pICH54011 (Position 1 linker, Addgene #48065), pICSL11159 (estradiol inducer cassette, which activates the LexA promoter upon estradiol treatment), pICH41766 (End-linker, Addgene #48018), and the binary vector pICSL4723 (Addgene #48015). To generate Marchantia expression vectors, gene fragments were assembled using the following components: AttL1 and AttL2 sequences (PCR-amplified with BsaI-flanking sites) pICSL50009 (6xHA, TSL SynBio) or pICSL50007 (3xFLAG, Addgene #50308) and the binary vector pICH47742 (Addgene #48001) as the entry vector. The completed entry constructs were then introduced into pMpGWB168 (XVE:GW) via LR recombination reactions (Furuya *et al*, 2022b). All resulting constructs were transformed into A. tumefaciens GV3101 (pMP90) by electroporation.

### Protein Immunoblotting

Protein samples were prepared from 6 leaf discs (8 mm diameters) in *N. benthamiana* experiments at 1 or 2 d after agroinfiltration. Leaf samples were then ground into fine powder and homogenized in 150 ul of 2x LDS sample buffer (NuPAGE LDS Sample Buffer). Protein samples from *Marchantia* were prepared from 5 tissue discs (4 mm diameter) with 100 μL of 2× LDS sample buffer. Immunoblotting was performed with HA-probe (F-7) horseradish peroxidase (HRP) (sc-7392 HRP, Santa Cruz Biotech, 1:5,000 dilution), anti-flag coupled with HRP (Sigma-Aldrich A8592, 1:5,000 dilution) or primary anti-GFP antibody (11814460001, Roche, 1:2,500 dilution) combined with secondary HRP-linked anti-mouse IgG (NXA931-1ML, Amersham, 1:5,000 dilution). Total protein loading was visualized by staining nitrocellulose membranes with Ponceau S solution (Sigma-Aldrich, P7170).

### Marchantia transformation

*M. polymorpha* transformation was done using Agrobacterium-mediated thallus regeneration method as described previously (Kubota *et al*, 2013). Cefotaxime (Duchefa C0111, 125 μg ml⁻¹), hygromycin B (Duchefa H0192, 15–25 μg ml⁻¹), and/or sulfadiazine (Sigma-Aldrich S6387, 5 μg ml⁻¹) were used to select transformants on half-strength MS-B5 medium. Stable transformants were obtained by subculturing gemmae from T1 thalli, and experiments were conducted using T2 or later generations.

### Ion leakage assays

Ion leakage assays were performed essentially as described in Hatsugai and Katagiri (2018) (<u>Hatsugai and Katagiri 2018</u>). Measurements were performed at 3 days postharvest with a compact conductivity meter (LAQUAtwin-EC-33, Horiba Scientific). Five leaf discs (4 mm diameter) were harvested from different thalli and immersed in 2 mL ddH_2_O as 1 biological replicate. Each measurement contains 3 biological replicates.

### Confocal microscopy

For experiments conducted in *N. benthamiana*, confocal microscopy was performed using a Zeiss LSM880 with samples collected at 2 dpi. Argon ion lasers (457/488/514 nm) were used to visualize eYFP (excitation 515 nm), and HeNe lasers (594 nm) were used to visualize RFP (excitation 594 nm). Images were collected from at least three independent plants per experimental replicate, with observations taken from at least three distinct regions of the tissue per replicate. Each experiment was repeated twice, yielding consistent results.

### RNA isolation, library preparation and sequencing

*N. benthamiana* and *Marchantia* samples were collected 5 hours and 24 hours after estradiol treatment, respectively. RNA isolation was performed using Spectrum Plant RNA Extraction Kit (Protocol A) with on-column DNAse treatment following the manufacturer’s instructions. RNA integrity was evaluated using an Agilent TapeStation system (Agilent Technologies). Sequencing libraries were constructed from total RNA (in triplicate per treatment) using the VAHTS Universal V10 RNA-seq Library Prep Kit for Illumina (NR606, Vazyme) following the manufacturer’s protocol. Poly(A)+ RNA was isolated using VAHTS mRNA Capture Beads 2.0 (N403, Vazyme). Libraries were indexed using VAHTS Multiplex Oligos Set 4 and Set 5 for Illumina (N321/N322, Vazyme) and purified with VAHTS DNA Clean Beads (N411, Vazyme). Library quality and fragment size distribution were assessed on an Agilent TapeStation system, and library concentrations were determined using a Qubit Fluorometer (Thermo Fisher Scientific). Indexed libraries were pooled at equimolar concentrations and sequenced on an in-house Illumina NextSeq 2000 instrument using a P3 200-cycle flow cell.

### Differential gene expression analyses

We first analyzed raw sequencing reads with FastQC for quality control (https://www.bioinformatics.babraham.ac.uk/projects/fastqc/). Reads were then aligned to the appropriate genome (*M. polymorpha* v5.1, https://marchantia.info/download/tak1v5.1/; N. benthamiana draft genome NbLAB350, https://www.nbenth.com/) using HISAT2 (Kim *et al*, 2019). featureCounts package was used to obtain raw read counts for downstream analysis (Liao *et al*, 2014). DEGs were identified with DESeq2 following pairwise comparisons between controls (GUS-eYFP control for *N. benthamiana* experiments and mCitrine-HA control for Marchantia experiments). We focused only on DEGs with a strict cutoff (absolute LFC [log2 fold change] ≥ 2 and adjusted P-value ≤ 10^−3^ for *N. benthamiana* experiments and absolute LFC [log2 fold change] ≥ 1 and adjusted P-value ≤ 10^−3^ for Marchantia experiments) when performing hierarchical clustering of samples. All raw fastq data are accessible through the NCBI short read archive (SRA) under the BioProjectID: PRJNA1567435

### Statistics

Statistical details of experiments can be found in the corresponding figure legends. Here, the identity of the statistical tests used, the exact value of *n* (i.e. number of independently harvest liverworts), and dispersion and precision measures are given (error bars represent mean ± SD, *P*-value cutoffs, etc.).

## ACKNOWLEDGEMENTS

We thank the TSL SynBio platform for access to the cloning vectors used in this study. We also thank Jiorgos Kourelis, Adeline Harant, and Mauricio Contreras for guidance on NLR codon optimization and gene synthesis strategies. We thank past and current members of the Carella lab and the SchoBozKa community for insightful discussions on NLR biology and evolution.

## AUTHOR CONTRIBUTIONS

K-S.C., P.D., S.K., T.O.B., and P.C. designed the research; K-S.C., K.R., T.I., and H.C. performed the research; K-S.C., K.R., H.C., and P.C. analyzed the data; K-S.C., T.I., H.C., and P.C. prepared figures and final datasets; K-S.C wrote the initial draft of the manuscript; P.C. edited the manuscript with contributions from all authors.

## DECLARATION OF GENERATIVE AI USE

During the preparation of this work the authors used Claude (Anthropic) to check the manuscript for internal consistency and to assist with the data analysis. After using this tool, the authors reviewed and edited the content as needed and take full responsibility for the content of the publication.

## DECLARATION OF INTERESTS

S.K. and T.O.B receive funding from industry for NLR biology and have co-founded a start-up company (Resurrect Bio Ltd.) related to NLR biology. S.K., P.C., and K-S.C have filed patents on NLR biology.

## DATA AVAILABILITY

All relevant gene identifiers are presented in the manuscript and in the supporting information.

## FUNDING

P.C. is supported by the UKRI (UK Research and Innovation); Biotechnology and Biological Sciences Research Council (BBSRC) Institute Strategic Programme APH (BB/X010996/1) and The Royal Society (RGS\R2\242006). P.D. and H.C. are supported by European Research Council Starting Grant “R-ELEVATION” (grant agreement 101039824). T.B. and T.I. are supported by Biotechnology and Biological Sciences Research Council (BBSRC) (BB/X016382/1) and Bezos Earth Fund through the Bezos Centre for Sustainable Protein (BCSP/IC/001). S.K. is supported by the Gatsby Charitable Foundation (https://ror.org/0290hax27), the Biotechnology and Biological Sciences Research Council (BB/P012574, BBS/E/J/000PR9795, BBS/E/J/000PR9796, BBS/E/J/000PR9797, BBS/E/J/000PR9798), the European Research Council (743165), the Engineering and Physical Sciences Research Council (EP/Y032187/1) Google (United Kingdom; Bifrost), and The Khalifa Center for Genetic Engineering and Biotechnology.

## SUPPLEMENTARY INFORMATION

**Figure S1. Functional validation of non-flowering CC-NLRs from CC_MAEPL_ and CC_RPW8_ clades expressed in *Nicotiana benthamiana***

**Figure S2. Immunoblots of non-flowering CC-NLRs from CC_MAEPL_ and CC_RPW8_ clades expressed in *Nicotiana benthamiana*.**

**Figure S3. Non-flowering CC-NLRs act autonomously in *Nicotiana benthamiana***

**Figure S4. Conserved sequence motifs in CC_MAEPL_ and CC_RPW8_ immune receptor clades**

**Figure S5. Immunoblots of CC-NLR receptor variants expressed in *Nicotiana benthamiana***

**Figure S6. CC_MAEPL_-NLR subcellular localization in *Nicotiana benthamiana***

**Figure S7. Extended phenotyping of CC-NLR autoactivation in *Marchantia polymorpha***

**Figure S8. Expression dynamics of shared orthologous genes responding to CC-NLR autoactivation in divergent plants**

**Supplemental Data S1. RNA-sequencing analysis of CC-RPW8-NLR activity in diverse plants**

**Supplemental Data S2. Primer and construct sequences**

