## Supplementary Information for "Functional conservation amid diversification of coiled-coil NLR immune receptors across land plants"

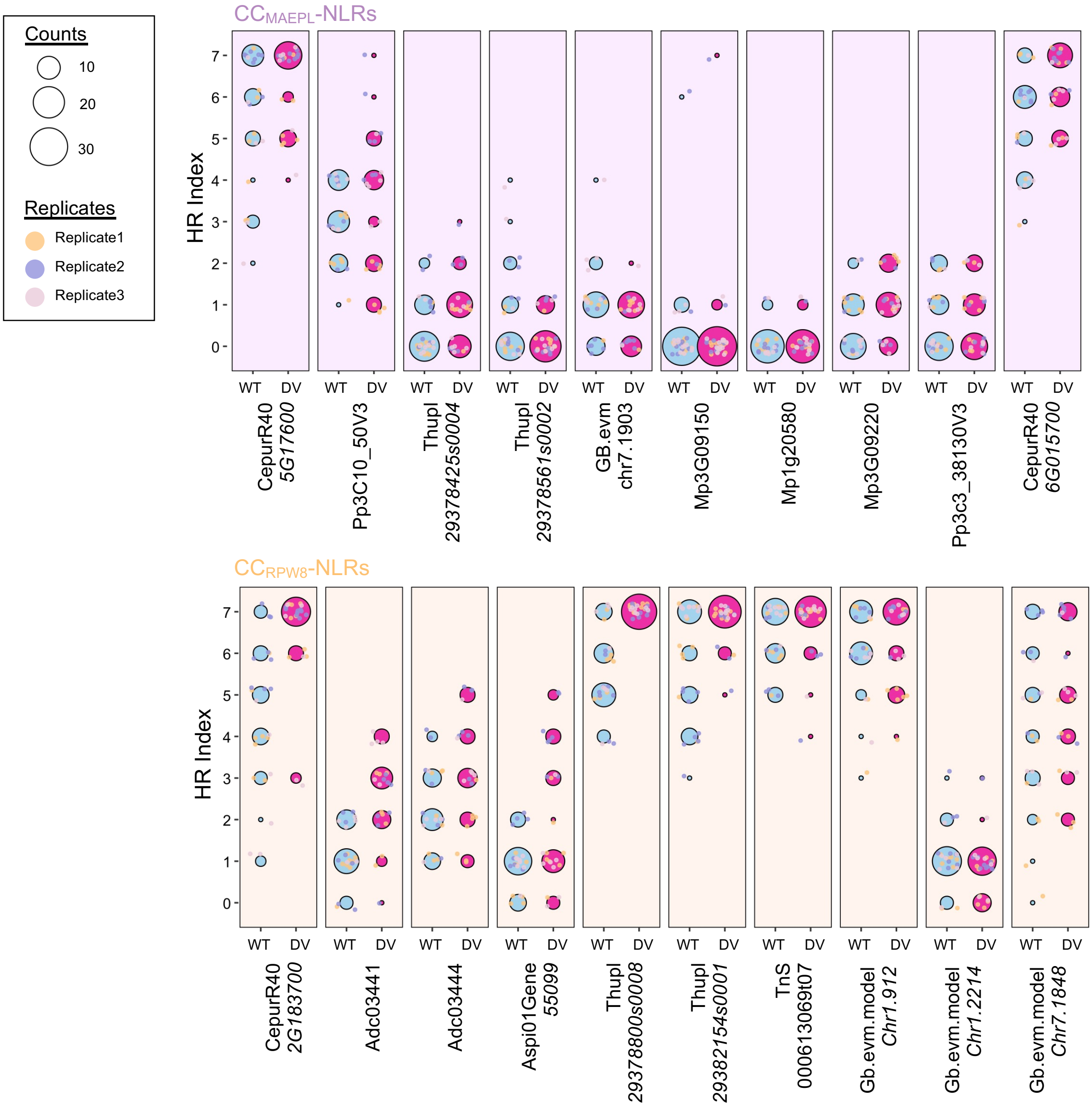



**Figure S1. Functional validation of non-flowering CC-NLRs from $CC_{MAEPL}$ and $CC_{RPW8}$ clades expressed in *Nicotiana benthamiana*.**

Quantification of hypersensitive response (HR) cell death caused by the transient expression of CC-NLRs in *N. benthamiana* leaves. Scoring (HR index) was performed 7 d post agroinfiltration and is represented as dot plots. Dot size reflects the number of samples with a given score, while different colors indicate individual experimental replicates. Each experimental replicate was performed independently and includes at least six infiltration sites from different plants (n=6).

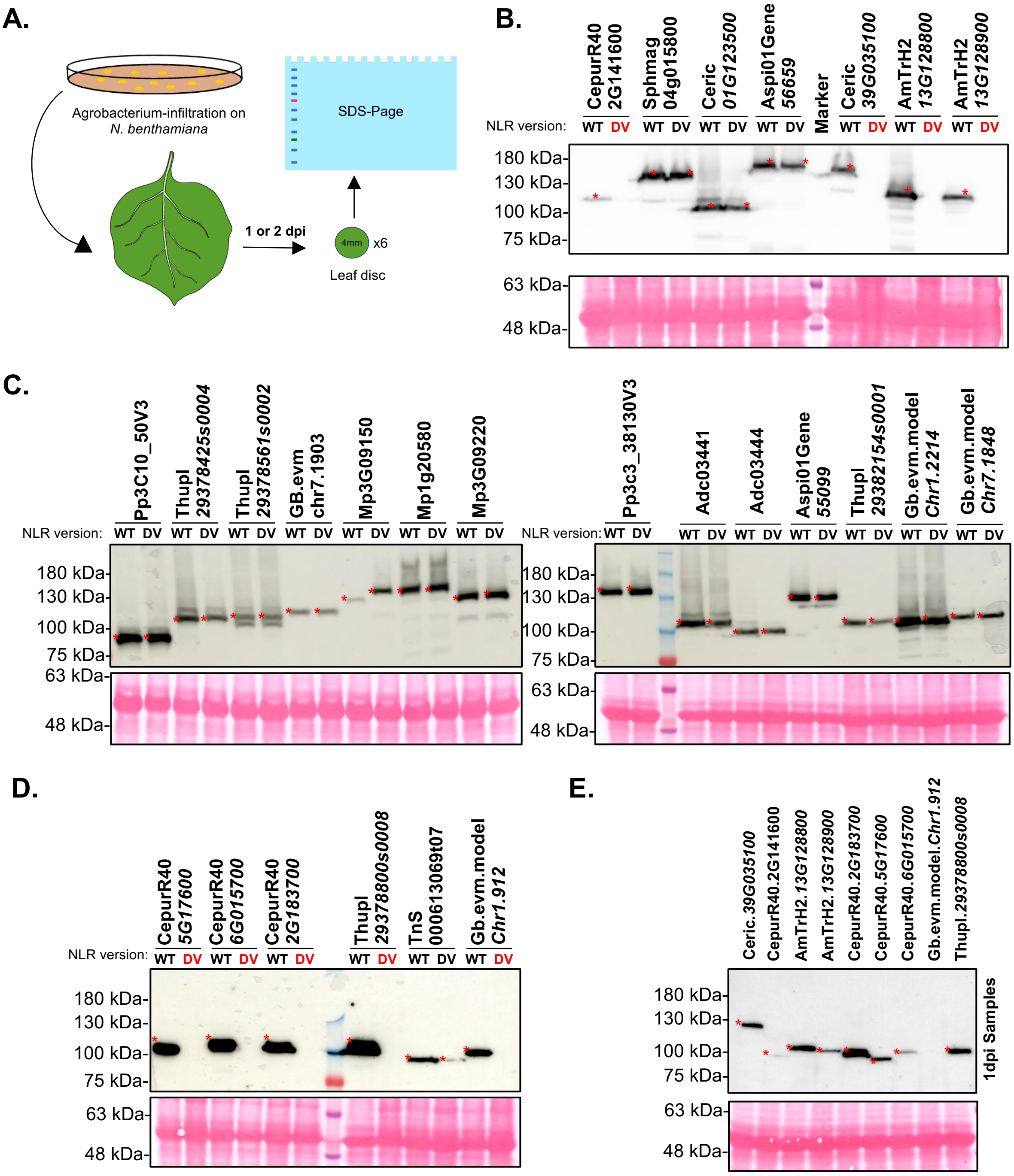


**Figure S2. Immunoblots of non-flowering CC-NLRs from $CC_{MAEPL}$ and $CC_{RPW8}$ clades expressed in *Nicotiana benthamiana*.**

**A.** Schematic illustration of sample collection for immunoblot analysis of agro-infiltrated samples. Six leaf discs (4 mm) were harvested from *N. benthamiana* leaves 1 or 2 days post-infiltration (dpi) and prepared for SDS-PAGE. Anti-HA immunoblots of all tested NLR variants shown in Fig. 1. **B., C. & D.** Anti-HA immunoblots for all tested NLR variants shown in Fig. S1A. **E.** Anti-HA immunoblot for constructs that strongly induced cell death in previous experiments, using samples collected 1 day post-infiltration. Constructs labeled in red were undetectable in the immunoblot for samples collected at 2 days post-infiltration. Red asterisks (*) indicate the correct protein band for each corresponding construct. Rubisco loading control was visualized using Ponceau stain (PS). The experiment was conducted twice.

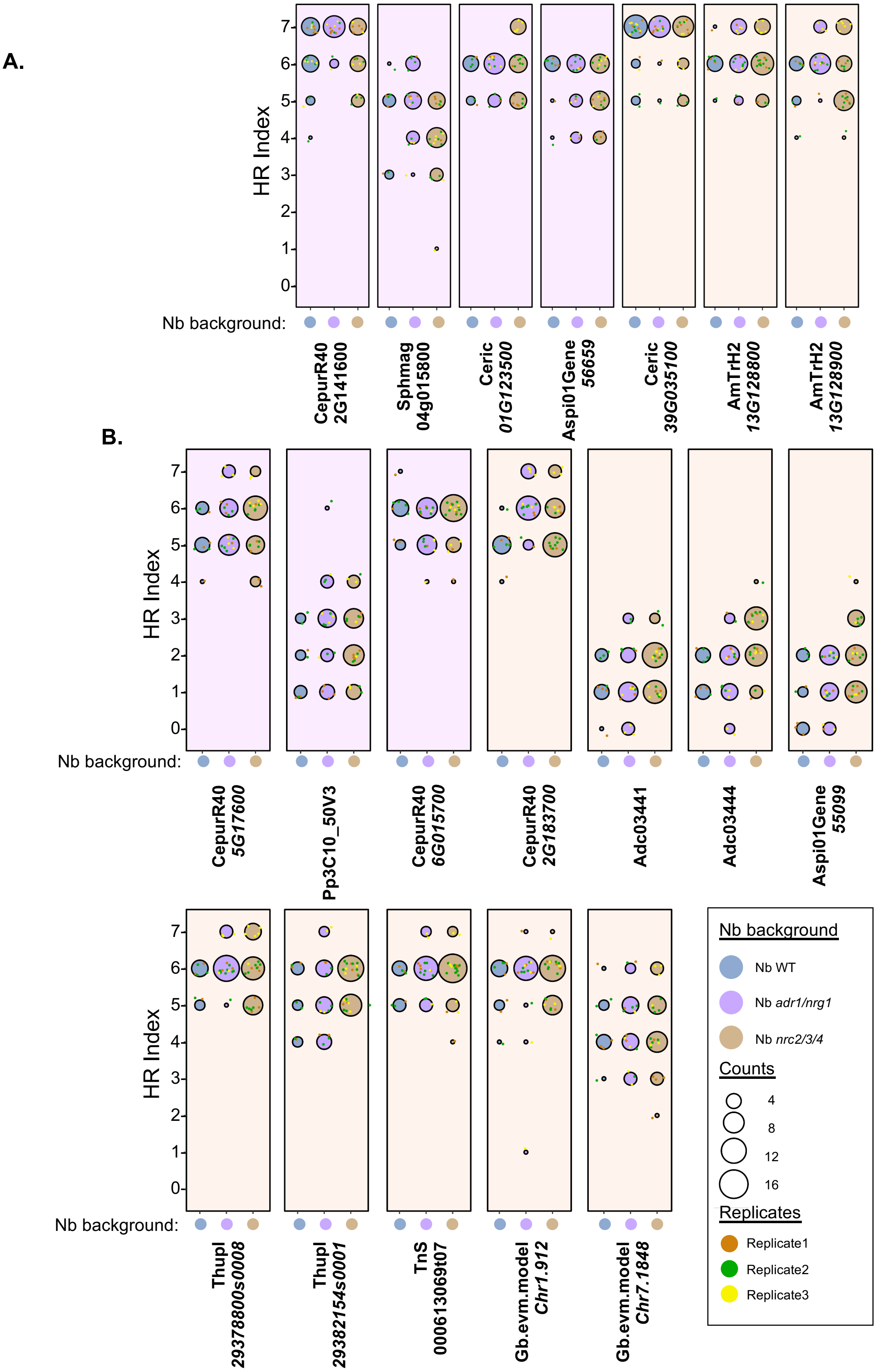



**Figure S3. Non-flowering CC-NLRs act autonomously in *Nicotiana benthamiana.*** Hypersensitive response (HR) cell death caused by the transient expression of CC-NLRs in helper NLR knockout mutant backgrounds. DV (autoactive) variants of cell death inducing constructs from both MAEPL and RPW8 clades were tested for helper NLR dependency on WT*, adr1/nrg1* double knockout *and nrc2/3/4* triple knockout *Nicotiana benthamiana* leaves Scoring (HR index) was performed 7 d post agroinfiltration and is represented as dot plots. Dot size reflects the number of samples for a given score, while different colors indicate independent experimental replicates. Each replicate includes at least six infiltration sites from independent plants.

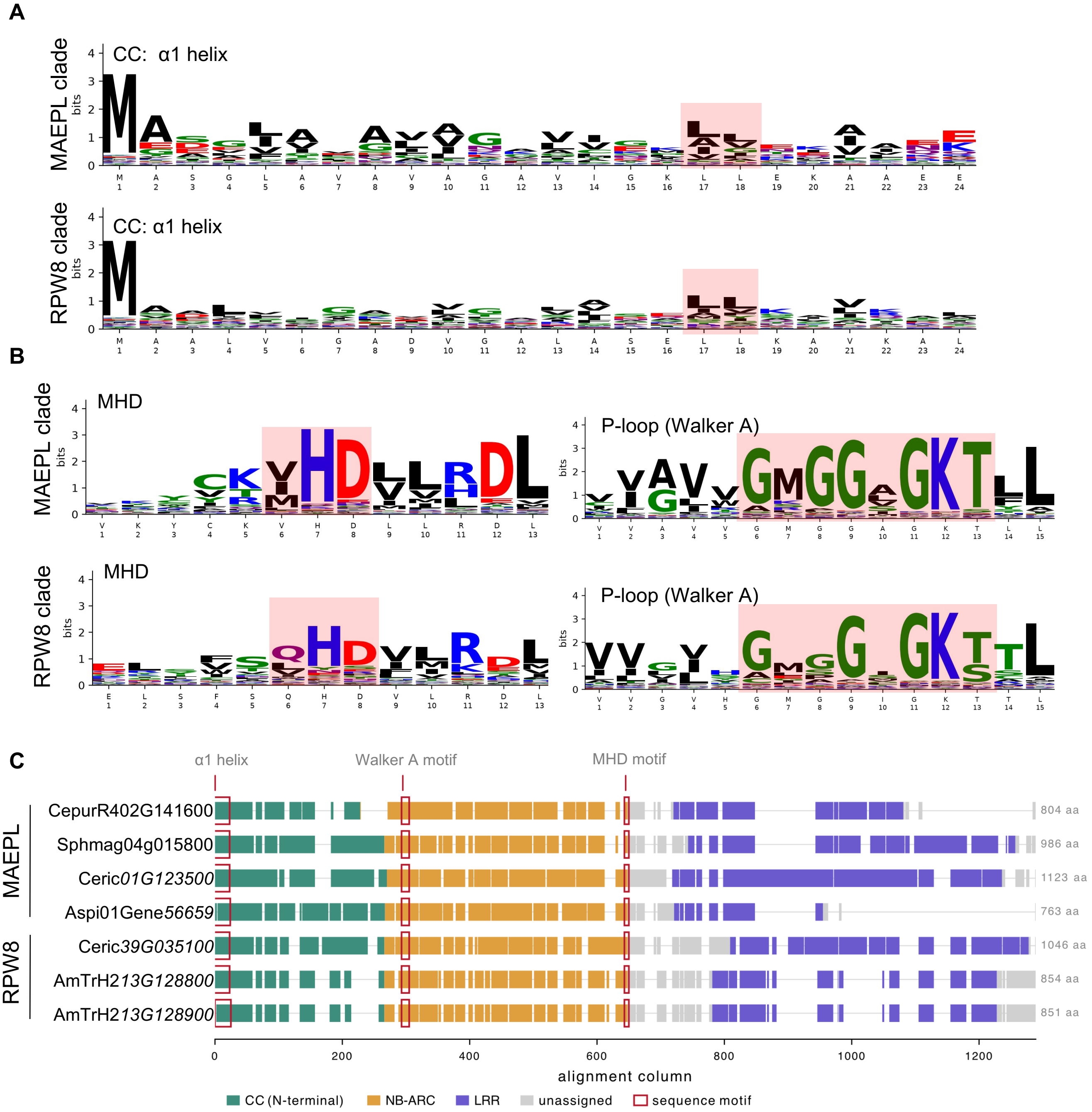



**Figure S4. Conserved sequence motifs in $CC_{MAEPL}$ and $CC_{RPW8}$ immune receptor clades.**

**A.** Sequence logos of coiled coil (CC) domain α1 helix residues from $CC_{MAEPL}$ and $CC_{RPW8}$ immune receptors with conserved leucine residues highlighted in pink. **B.** Sequence logos of ‘MHD’ and P-loop (Walker A) motifs from the NB-ARC domains of $CC_{MAEPL}$ and $CC_{RPW8}$ clade immune receptors with conserved and functionally relevant residues highlighted in pink. **C.** Schematic showing the location of conserved functional motifs for each of the $CC_{MAEPL}$ and $CC_{RPW8}$ immune receptors tested in this study. Motif locations are highlighted by red boxes.

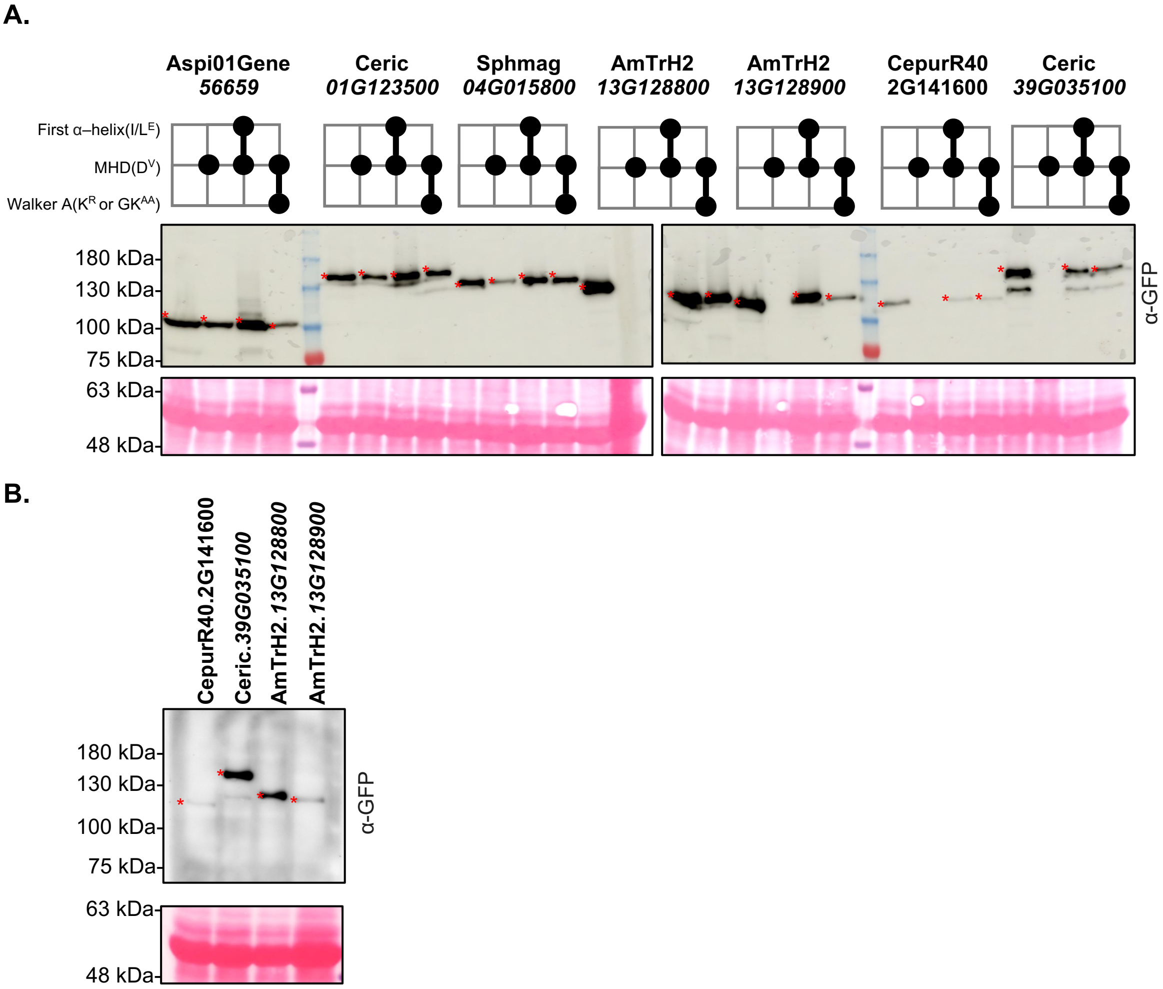


**Figure S5. Immunoblots of CC-NLR receptor variants expressed in *Nicotiana benthamiana***

**A.** Anti-GFP immunoblots for samples show in Fig. 2b. **B.** Anti-GFP immunoblots for constructs that strongly induced cell death in previous experiments, using samples collected 1 day post-infiltration. Red asterisks (*) indicate the correct protein band for each corresponding construct. Rubisco loading control was visualized using Ponceau stain (PS). Experiments were performed twice with similar results.

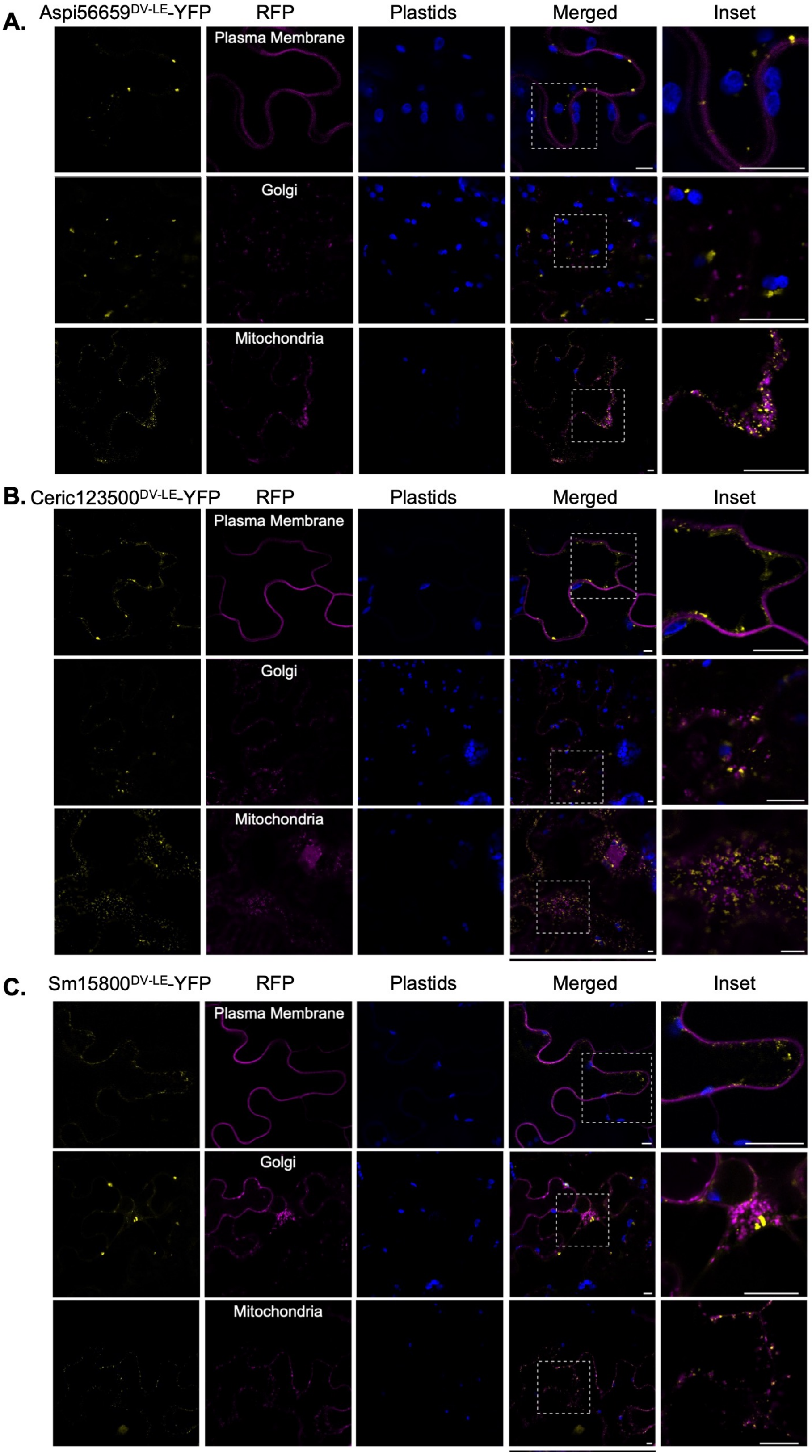



**Figure S6. $CC_{MAEPL}$-NLR subcellular localization in *Nicotiana benthamiana*.** Confocal laser scanning microscopy of YFP-tagged (C-terminus) $CC_{MAEPL}$-NLRs (DV-LE mutant background: autoactivated ‘DV’ but non-functional α1 helix ‘LE’ ) transiently expressed in *Nicotiana benthamiana* leaves. **A.** Aspi56659$^{DV-LE}$-YFP (Aspi01Gene56659 from the fern *Alsophila spinulosa*), **B.** Ceric.12350$^{DV-LE}$-YFP (Ceric.01G123500 from the fern *Ceratopteris richardii*), and **C.** Sm15800$^{DV-LE}$-YFP (Sphmag.04g015800 from the moss *Sphagnum magellanicum*) were assessed alongside RFP-tagged compartment markers for the plasma membrane (RFP:Remorin1.3), golgi (GmMan11-49:mCherry), and mitochondria (ScCOX41-29:mCherry). Plastid autofluorescence is false colored blue. This experiment was performed 2 times with similar results. Scale bars = 10 µm.

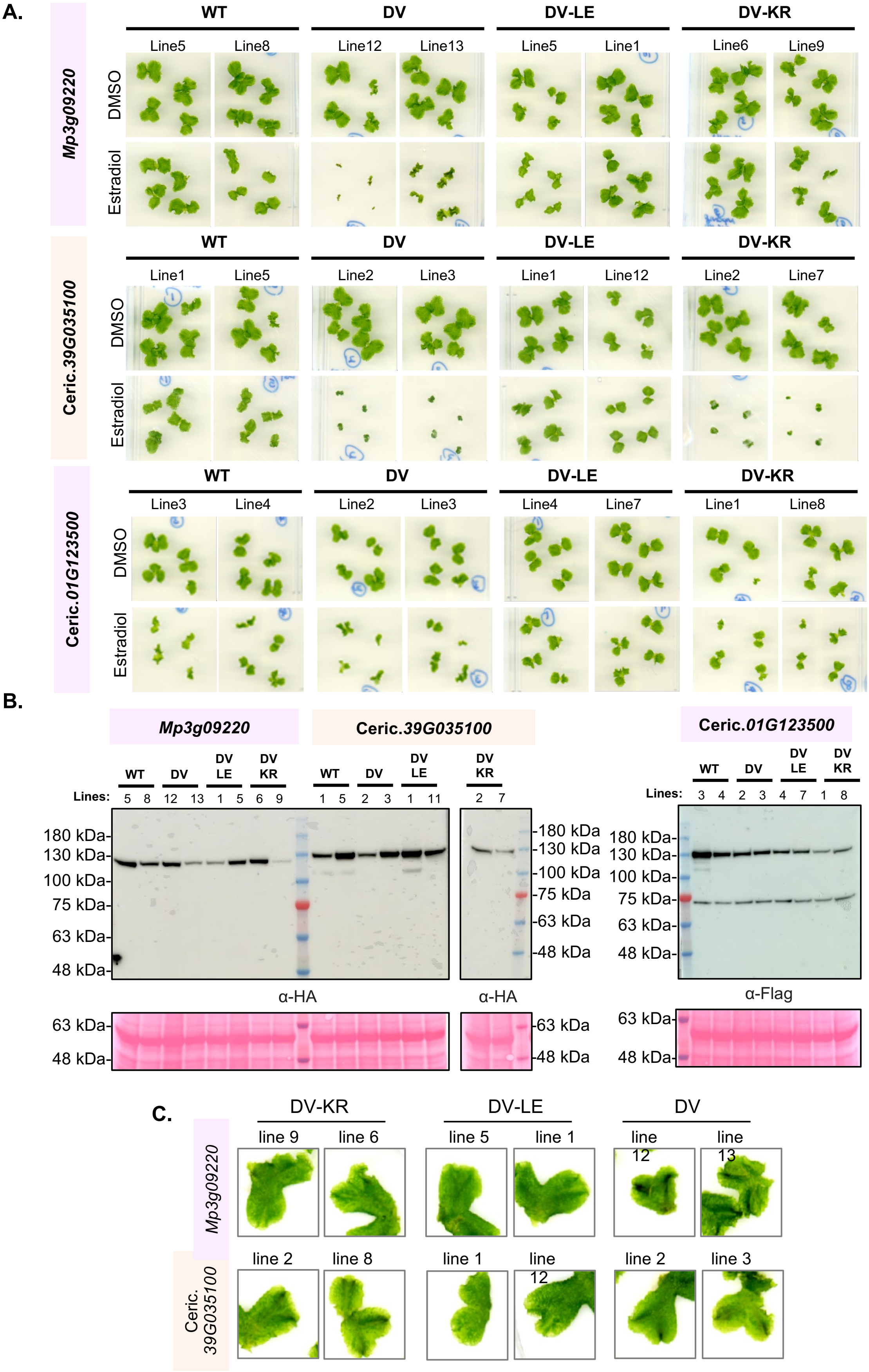


**Figure S7. Extended phenotyping of CC-NLR autoactivation in *Marchantia polymorpha***

**A.** Macroscopic phenotypes of *Marchantia* transgenic lines expressing different CC-NLR variants were assessed, including wild-type (WT), autoactive (DV), and DV variants also carrying mutations in primary alpha helix (DV-LE) or the P-loop/Walker A motif (DV-KR). The NLRs analyzed were from the $CC_{MAEPL}$ clade (Mp3g09220 and Ceric.01G123500) and the $CC_{RPW8}$ clade (Ceric.39G035100). Phenotyping was performed 14 days after germination on plates supplemented with either DMSO or 10 µM estradiol. Two independent lines were evaluated for each construct, and the experiments were repeated twice (n=4 plants per experiment). **B.** Anti-HA or Anti-flag immunoblot using 1 day post treatment samples for validating protein expression for each constructs. **C.** Macroscopic phenotypes of DV, DV-KR, and DV-LE variants of indicated CC-NLRs 3-week-old *Marchantia* thalli at 3 days post pressure infiltration with 50 µM estradiol. Performed twice with similar results (n=6 plants per treatment per experiment).

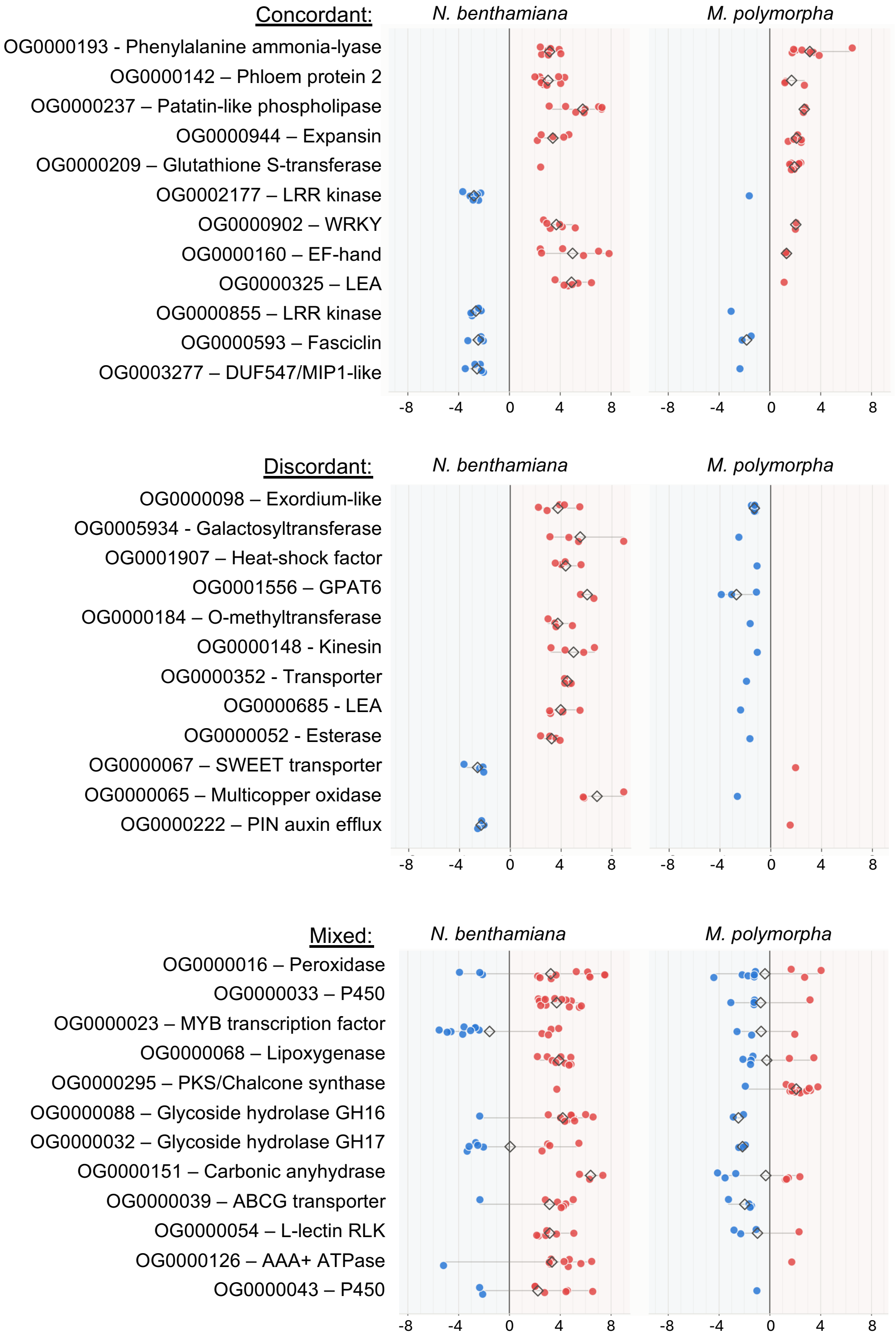


**Figure S8. Expression dynamics of shared orthologous genes responding to CC-NLR autoactivation in divergent plants**

Expression plots of common differentially expressed orthologous genes responding to autoactive $CC_{RPW8}$-$NLR^{DV}$ induction in *Marchantia polymorpha* and *Nicotiana benthamiana.* Orthogroups (OG) are shown on the Y axis and the mean log2-Fold Change values (X-axis) of each indicated OG are shown for each species. OGs responding in a concordant (same direction for all genes of a given OG in both species), discordant (opposite direction for all genes of a given OG in each species), or mixed (mixed directions of OG expression in either/both species) manner are shown in separate plots. Related to Figure 5E.
